# mRNA vaccine-launched protein nanoparticles elicit superior B-cell activation and protection from viral disease

**DOI:** 10.64898/2026.12.16.774315

**Authors:** Alexandra C. Walls, Meghan Marquette, Prutha Tarte, Joseph D. Murphy, Huitian Diao, Samuel Hurbines, Gavin M. Palowitch, Charles L. Dulberger, Yiling Qiu, Alex Ratner, Gauri Mahimkar, Nelson R. Wu, Laura Hoon-Hanks, Alibek Galeev, Harman Malhi, Ehsan Mehravar, Hossam Hefesha, Leela R.L. Davies, Richard B. Gaynor, Asaf Poran, Adam Zuiani

## Abstract

For recombinant protein vaccines, assembly of antigens into large multimeric nanoparticles enhances immune responses compared with monomeric or small oligomeric forms of the same target. It is unknown if this hierarchy extends to mRNA vaccines, especially since mRNA can additionally generate integral membrane variants arrayed on the cell surface. We used M1 from monkeypox virus as a model antigen in mice to explore the optimal protein architectures for mRNA vaccines, comparing monomeric, trimeric, membrane and protein nanoparticle-displayed M1 delivered by mRNA immunization. mRNA encoding nanoparticle-displayed M1 elicited stronger and broader germinal center B-cell responses and superior antibody production, translating to enhanced protection from orthopoxvirus challenges. In contrast, membrane-anchored M1 induced more consistent T-cell responses, highlighting a potential trade-off between humoral and cellular immunogenicity. These findings show that optimal antigen design for mRNA vaccines depends on the desired immune profile and support integrating mRNA and protein nanoparticle technologies in next-generation vaccines.

## MAIN

Following their success responding to the coronavirus disease 2019 (COVID-19) pandemic, mRNA vaccines have become an important biotechnology platform with hundreds of ongoing clinical trials in infectious diseases and oncology.^1,2^ Despite this broad application, fundamental questions about how best to encode protein targets by mRNA remain unresolved. For mRNA vaccines, antigens are synthesized within transfected host cells and can be designed for secretion or for display on the plasma membrane as integral membrane proteins. Membrane display of the Severe Acute Respiratory Syndrome Coronavirus 2 (SARS-CoV-2) spike protein was employed in both BioNTech-Pfizer’s BNT162b2 and Moderna’s mRNA-1273 COVID-19 mRNA vaccines, and this strategy is commonly used across indications.^3–8^ However, further optimizing the form and localization of proteins encoded by mRNA vaccines has the potential to tune both the magnitude and qualitative features of elicited immune responses, offering opportunities to optimize next-generation mRNA vaccines.

Studies of recombinant protein vaccines have established a clear relationship between size and valency with immunogenicity: monomeric proteins are inferior to oligomers formed from the same component, and highly multivalent virus-like particles or protein nanoparticles are superior to both.^9–12^ In principle, mRNA vaccines can produce each of these forms of secreted antigens with an additional unique possibility of encoding integral membrane variants for cell-surface display. However, whether the potency hierarchy observed for recombinant protein vaccines applies to mRNA vaccines is unclear, especially with respect to the comparison between membrane display and secreted forms. Membrane display has the potential for highly multivalent arrays of antigen on the plasma membrane, even for proteins that do not naturally oligomerize. Clinical studies of mRNA vaccination indicate that membrane-displayed antigen can achieve many of the hallmarks of high valency immunogens in human participants, including strong germinal center (GC) induction, affinity maturation and durable antibody production.^13,14^ However, direct pre-clinical comparisons of carefully engineered antigen panels are needed to elucidate potential differences between the antigen formats available for mRNA vaccines.

The M1 protein of monkeypox virus (MPXV) provides a tractable model antigen to address universal design questions for mRNA vaccines. MPXV is an orthopoxvirus and the causative agent of mpox.^15,16^ Two recent MPXV outbreaks in 2022 and 2024 were declared Public Health Emergencies of International Concern by the World Health Organization and led to a resurgence in orthopoxvirus vaccine development.^17,18^ These efforts include two investigational mRNA vaccines currently in clinical trials, BioNTech’s BNT166a and Moderna’s mRNA-1769, both of which encode M1 as an integral membrane protein.^19–22^ M1 and its orthologs are well-expressed globular proteins and key targets of neutralizing antibody responses.^23,24^ Immunization with M1 alone can protect mice from lethal orthopoxvirus challenge with vaccinia virus (VACV), although some breakthrough disease is still observed.^19^ M1 is a monomeric, single domain protein which allows for flexible antigen design, and immunity to M1 can be interrogated from many angles including total binding antibody responses, functional antibody responses, and CD4^+^ and CD8^+^ T-cell induction. Using the VACV infection model, these immunogenicity data can then be correlated to protection from orthopoxvirus disease, with VACV preferred to MPXV as the latter induces disease only in immunodeficient mice.^25,26^ These features make M1 an ideal target to define general principles of antigen design for mRNA vaccines with direct relevance to orthopoxvirus vaccine development.

Here, we use M1 as a model antigen to study immune responses and protection from infection in mice following immunization with representative M1 antigen architectures encoded on mRNA vaccines. We compare mRNA-launched soluble monomer (M1.Mono), soluble homotrimer (M1.Tri), plasma membrane (M1.TM) and secreted protein nanoparticle-displayed (M1.NP) forms of M1 and demonstrate that M1.NP elicits robust, diverse GC responses, superior antibody production and protection from orthopoxvirus disease. However, this humoral advantage may be balanced by reduced T-cell responses, especially compared to M1.TM, illustrating how encoded antigen architecture can differentially shape immunity after mRNA vaccination.

## RESULTS

### M1 ectodomain-containing antigenic variants express well *in vitro*

We first designed four M1 antigens with different expected localizations and multimeric states (Figure 1A and Figure S1A). Specifically, each vaccine-encoded protein contains an exogenous herpes simplex virus (HSV) gD signal peptide (SP) followed by the M1 ectodomain. The M1 ectodomain sequence is derived from clade IIb MPXV and includes three asparagine to glutamine substitutions to eliminate N-linked glycans not found in native M1. The vaccine mRNA-encoded proteins differ in the composition of their C-termini. The first construct, M1.Mono, comprises only the SP and M1 ectodomain to be secreted as a soluble monomer. M1.Tri includes a C-terminal T4 fibritin trimerization (“foldon”) domain to generate a trimeric secreted form.^27–29^ M1.TM was designed as an integral membrane protein with a C-terminal transmembrane (TM) domain from HSV gD fused via a flexible glycine-serine linker. A non-native TM domain was selected to ensure that each construct contains identical MPXV sequence components. Finally, the M1.NP construct includes the M1 ectodomain fused to a C-terminal glycine-serine linker and a *Helicobacter pylori* ferritin with the N19Q glycan-eliminating mutation to generate a secreted 24-mer M1-nanoparticle.^30,31^ These constructs were generated both as plasmid- and as lipid nanoparticle (LNP)-formulated mRNA vaccines for *in vitro* and *in vivo* characterization.

**Figure 1:**
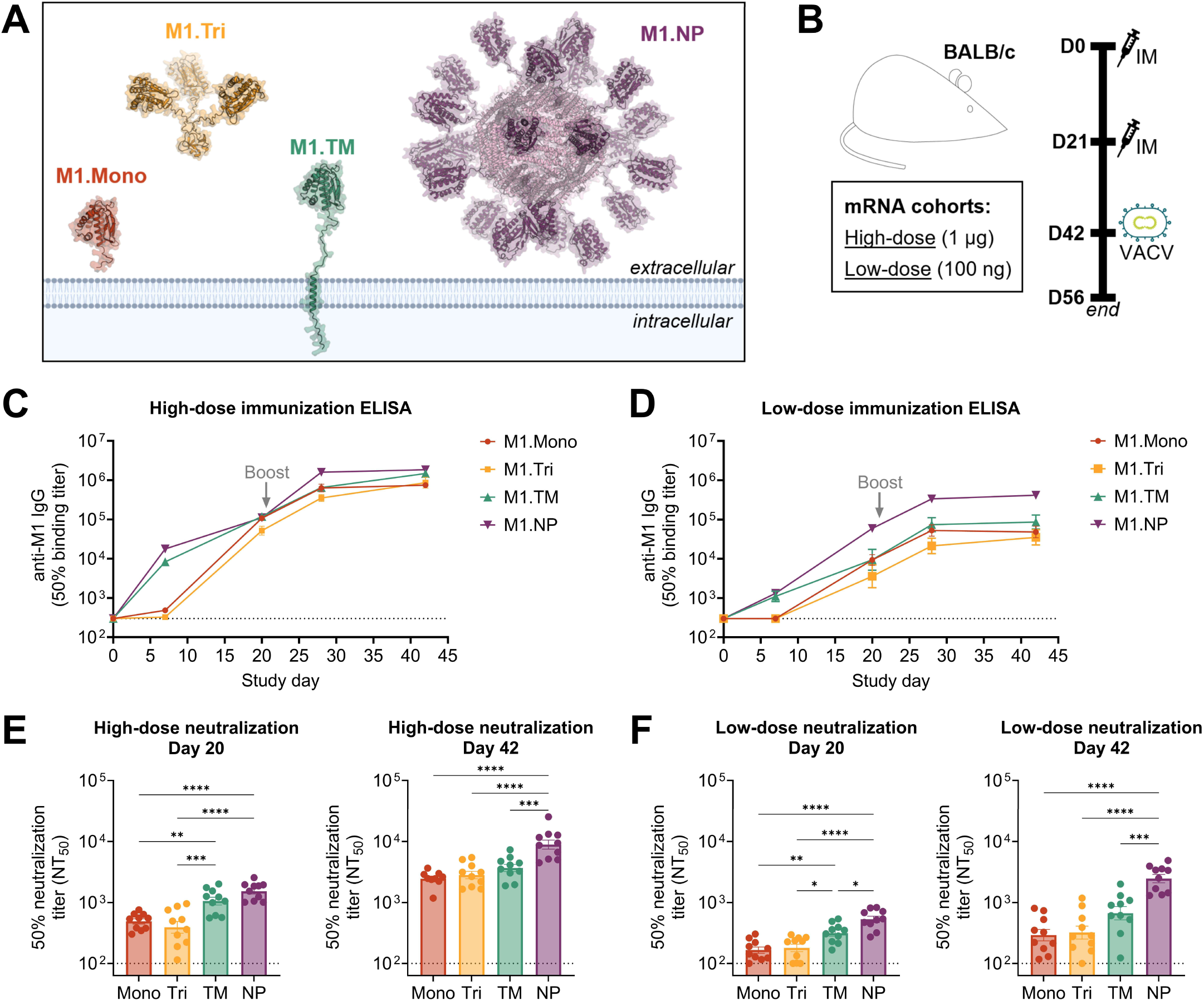
M1 antigen architecture minimally impacts serology at high mRNA dose but the NP form enhances responses at low dose. **(A)** Structural representation of the mRNA vaccine-encoded M1 antigen architectures using AlphaFold2 and compared to PDB ID 9LF8 for accuracy.^49^ **(B)** Experiment schematic illustrating the immunization and challenge of BALB/c mice. **(C & D)** Geometric mean 50% binding titers ±SEM determined by IgG ELISA are shown for high **(C)** and low **(D)** mRNA dose cohorts. The dashed line indicates lower limit of detection (LLOD). **(E & F)** 50% VACV-neutralizing antibody titers post-prime on Day 20 and post-boost on Day 42 are shown for high **(E)** and low **(F)** mRNA dose cohorts. Bars indicate geometric mean and errors bars are SEM. The dashed line indicates LLOD. For panels E & F, statistical significance was assessed using an ANOVA with Tukey’s multiple comparisons test: ∗ p < 0.05, ∗∗p < 0.01, ∗∗∗p < 0.001. Non-significant differences are not indicated.

Each design was characterized *in vitro* to confirm its expected cellular localization and assembly. Translation and localization were evaluated first using flow cytometry of mRNA-transfected 293T cells. Live cells and fixed and permeabilized cells were stained for M1 to evaluate cell-surface and total cellular M1 expression (Figure S1B-C). All four constructs could be readily detected in fixed and permeabilized transfected cells, and, per expectation, only M1.TM was strongly detected at the cell surface in live cells due to the C-terminal membrane anchor.

We next evaluated whether the secreted forms of M1 (M1.Mono, M1.Tri and M1.NP) were detectable in the supernatants of plasmid-transfected expi293F cultures. The quantity of secreted M1 in each condition was evaluated using quantitative Western blot as other common methods would be confounded by differences in antigen valency. We observed that all soluble constructs were successfully secreted outside of the cell at similar efficiencies (Figure S1D). We further characterized the size and homogeneity of the three secreted constructs with size exclusion chromatography (M1.Mono and M1.Tri), dynamic light scattering (M1.NP) and negative stain electron microscopy (M1.NP) (Figure S1E-G). All four constructs were confirmed to express, localize, and oligomerize as designed, enabling evaluation of the mRNA vaccines *in vivo*.

### The mRNA vaccine encoding M1.NP elicits superior antibody responses and protection from orthopoxvirus disease

A combined immunogenicity and VACV Western Reserve (VACV-WR) challenge experiment was designed to compare each M1 mRNA vaccine at high (1 µg) and low (100 ng) vaccine dose in BALB/c mice. Two dose levels were selected anticipating that the vaccine designs may be better distinguished at sub-optimal rather than saturating doses. VACV was selected as a representative orthopoxvirus challenge model because of the tractability of infection of immunocompetent mice and high homology between MPXV M1 and its VACV ortholog L1 (99% amino acid identity). Mice were immunized intramuscularly (IM) with mRNA vaccine or mock treated with phosphate-buffered saline (PBS) on Days 0 and 21 and challenged intranasally on Day 42 (Figure 1B). Serum antibody levels were measured throughout the study period prior to challenge by immunoglobulin G (IgG) enzyme-linked immunosorbent assay (ELISA) and VACV neutralization assays.

In the high-dose cohort, M1.TM and M1.NP elicited robust anti-M1 IgG titers early at Day 7 while M1.Mono and M1.Tri binding titers were nearly undetectable at this timepoint (Figure 1C). However, by Day 20 all four vaccines generated comparable binding titers that were similarly boosted by the second vaccine administration and maintained until the time of challenge. The low-dose cohort displayed similar IgG kinetics with reduced magnitude (Figure 1D). Unlike the high-dose cohort where all vaccine candidates roughly equalized binding titers prior to challenge, low-dose M1.NP-immunized mice achieved higher binding titers compared with other low-dose groups throughout the study period. In summary, both M1.TM and M1.NP generated a more rapid IgG response than M1.Mono or M1.Tri and, at sub-optimal dosing, M1.NP is distinguished from the other vaccine candidates in magnitude of IgG induction. VACV-neutralizing antibody titers were measured post-prime and post-boost on Days 20 and 42 (Figure 1E-F). Similar trends in neutralizing antibody induction were observed in high- and low-dose cohorts. On Day 20 post-prime, M1.TM and M1.NP generated the strongest responses, but post-boost, at Day 42, M1.Mono, M1.Tri, and M1.TM yielded similar titers while vaccination with M1.NP resulted in enhanced neutralizing antibody titers.

Following VACV challenge on Day 42, mice were monitored for weight loss and death until Day 56. Within the high-dose cohorts, mice immunized with M1.Mono and M1.Tri experienced high disease burden, with weight loss and 40% survival following viral challenge (Figure 2A-B). Mice immunized with either M1.TM or M1.NP had near complete protection from weight loss and 100% survival. In the low-dose cohorts, all mice had severe disease burden observed through weight loss, which was anticipated with the sub-saturating vaccine dose (Figure 2C-D). All mice immunized with M1.Mono or M1.Tri uniformly succumbed following viral challenge. M1.TM immunization achieved only 30% survival. Interestingly, M1.NP-immunized mice exhibited 70% survival, suggesting a modest benefit over M1.TM and considerable improvement from M1.Mono and M1.Tri.

**Figure 2:**
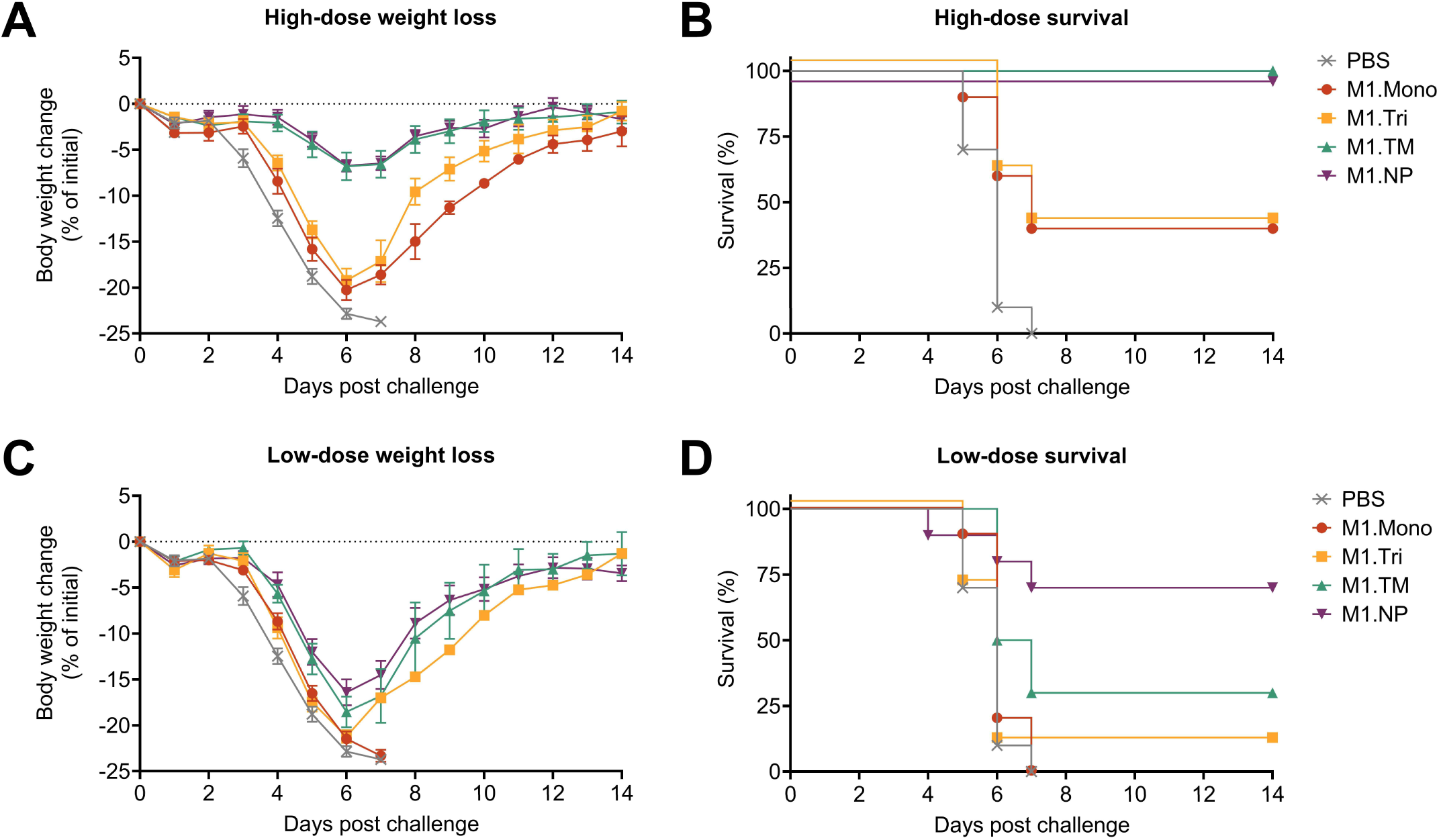
M1 antigen architecture affects protection from VACV challenge following both high and low dose mRNA immunizations. Weight loss and survival of BALB/c mice following **(A-B)** high-dose or **(C-D)** low-dose immunization and IN challenge with 5 × 10^4^ PFU VACV. For weight loss, mean values are plotted and error bars are SEM.

To further investigate differences in the protection offered by each antigen architecture, we conducted a MPXV clade IIb challenge study in CAST/Ei mice. CAST/Ei mice were immunized with 1 µg mRNA (high dose) on Days 0 and 21, challenged intranasally on Day 56 and sacrificed on Day 59 (Figure 3A). Vaccine efficacy was compared by measuring MPXV replication in the lungs three days post-infection (Figure 3B). Mice immunized with M1.Mono and M1.Tri had similar lung viral loads to mock immunized animals (Figure 3B). Mice immunized with M1.TM displayed a reduction in viral load while mice immunized with M1.NP showed significantly lower MPXV loads with many samples having undetectable titers. Collectively, the virus challenge data from the low- and high-dose VACV challenge cohorts and the MPXV challenge study demonstrate that improved antibody production and functionality via M1 display on protein nanoparticles is associated with enhanced protection from viral disease.

**Figure 3:**
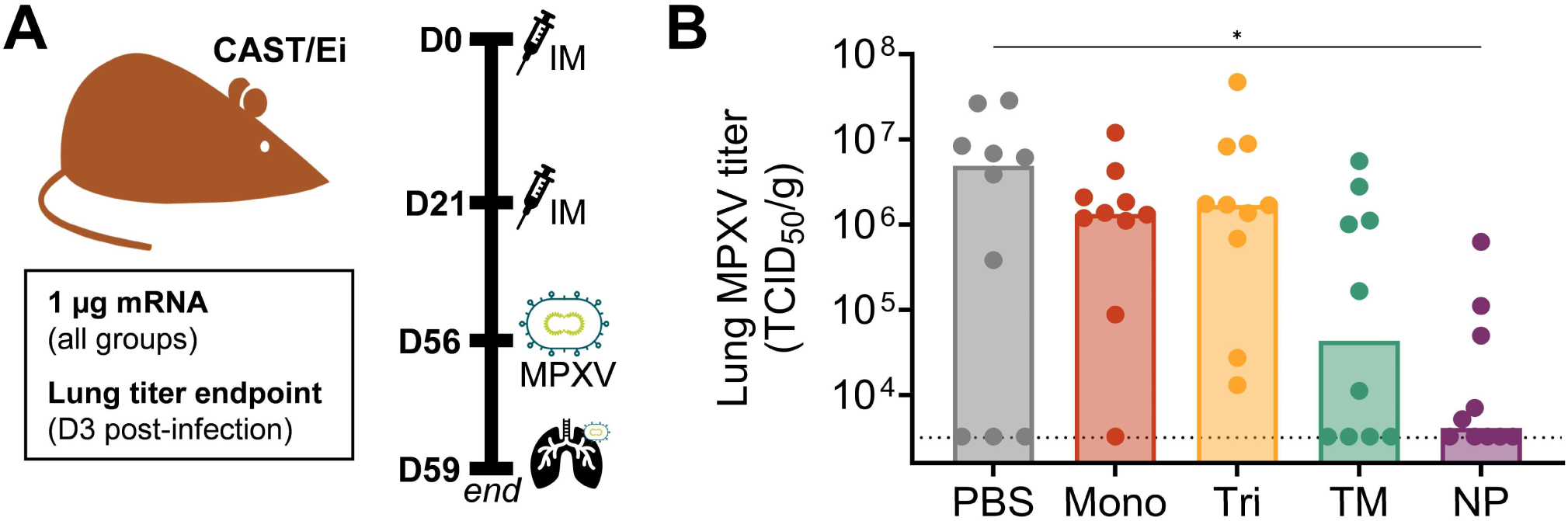
Control of clade IIb MPXV replication depends on antigen architecture. **(A)** Experiment schematic illustrating prime-and-boost immunization of CAST/Ei followed by clade IIb MPXV challenge and lung tissue collection. **(B)** The 50% tissue culture infectious dose (TCID_50_) method was used to determine lung viral loads 3 days post challenge. Statistical significance was assessed using a Kruskal-Wallis test with Dunn’s multiple comparisons test, with ∗ indicating p < 0.05. Non-significant differences are not indicated. LLOD is indicated by a gray dashed line and bars indicate median.

### mRNA encoding M1.NP generates a rapid and robust GC response with increased antibody diversity

We next sought to characterize lymphocyte activation following vaccination to better understand the mechanisms of enhanced protection from infection elicited by nanoparticle display. The formation of GCs is key to the generation of high affinity and durable antibody responses.^32,33^ To explore whether the different M1 architectures differ in their ability to activate B cells and elicit GC responses, we analyzed and sorted lymph node (LN) GC B cells from BALB/c mice on Days 4, 7, 10, 14 and 21 post IM immunization with 1 µg mRNA vaccine or PBS (Figure 4A).

**Figure 4:**
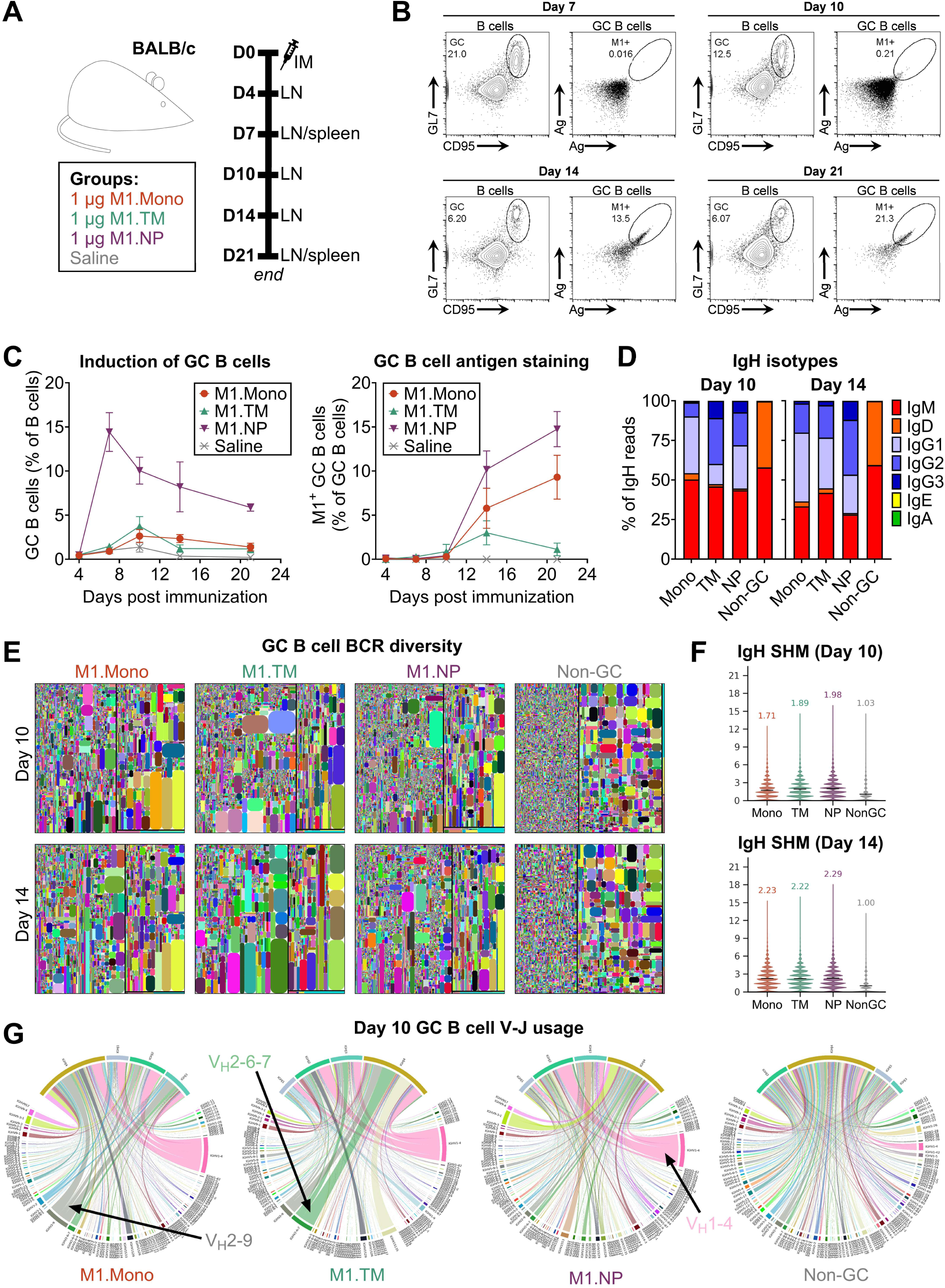
Immunization with M1.NP enhances GC induction and BCR diversity. **(A)** Experiment schematic illustrating immunizations groups and tissue collections. **(B)** Representative dot plots for total GC B cells (Live, Dump^−^CD19^+^B220^+^CD95^+^GL7^+^) and M1^+^ GC cells on Days 7, 10, 14, and 21. **(C)** Summary data for the fraction of GC B cells in the LN (left) and the fraction of M1^+^ cells among total GC B cells (right). **(D)** Bar plot showing each IgH isotype as a fraction of total reads on Days 10 and 14. **(E)** Clonal diversity representation of GC Ig repertoires for M1 mRNA vaccine groups or from non-GC total B cells from mock-vaccinated animals on Days 10 and 14. Each colored block represents a distinct clone and the size of the block is proportional to the number of B cells assigned to that clonal family. The data are arranged in sections with IgH, Igλ and Igκ clockwise from left. **(F)** IgH V gene mutation rates for GC B cells on Days 10 and 14. **(G)** Chord diagram displaying the V-J usage for IgH on Days 10 and 14 with J_H_1-4 at the top and V_H_ spread across the circle. Each V_H_ is depicted as a single distinct color irrespective of pairing. Width is proportional to observed frequency of V-J pairing. For panels B and D mean ± SEM is shown.

Induced GCs were detectable at Days 10 and 14 for M1.Mono and M1.TM immunized mice at moderate levels expected for a single vaccine administration, with mean peak GC B-cell responses of 2.7% and 3.7%, respectively (Figures 4B and 4C). M1.NP-immunized mice had a larger, more rapid and sustained GC B-cell response compared with the other vaccination groups, with a mean peak response of 14% on Day 7 with continuous GC responses through to Day 21. Monomeric M1-protein bait staining was used to measure antigen binding cells in the GC. M1 binding could not be detected in the early GC (Days 7 and 10), but at later timepoints M1 positivity accumulated, indirectly suggesting affinity maturation occurred comparably in all vaccine groups.

To complement the cellular analysis, we measured B-cell receptor (BCR) repertoire differences between groups. GC B cells from Day 7, 10, 14 and 21 were sorted, pooled, lysed and processed for bulk BCR sequence analysis. For saline control animals, non-GC B cells were sorted to serve as controls approximating the naïve repertoire. Data from Days 10 and 14 were selected as the focus of comparison since these are the timepoints where all immunization groups exhibited meaningful GC B-cell induction (Figure 4D-G, Figure S2). No major differences were observed in IgH isotype preference between immunization conditions (Figure 4D). M1.NP immunization was most clearly distinguished from M1.Mono and M1.TM in diversity of response, with greater clonal diversity observed for M1.NP compared with both other vaccine groups (Figure 4E). In all other respects, the GC B-cell repertoires were similar across groups despite the large differences observed in overall magnitudes of response. IgH somatic hypermutation (SHM) levels were remarkably consistent, suggesting enhanced affinity maturation is not a key mechanism of improved humoral responses for M1.NP (Figure 4F). Enrichment of particular V genes, such as V_H_1-4 and V_H_2-6-7, suggest common repertoire elements are preferred regardless of how M1 is delivered (Figure 4G). Together, these data suggest mRNA protein nanoparticle delivery of M1 either lowered the barrier for GC entry or facilitated maintenance of distinct clonal families without altering the dynamics of affinity maturation within the GC to maintain a strong and durable GC response compared with M1.Mono and M1.TM.

Simultaneously, we compared the vaccines’ abilities to elicit T-cell responses by measuring splenic M1-specific interferon gamma (IFN-γ) T-cell responses by Enzyme-Linked ImmunoSpot (ELISpot) on Days 7 and 21.Total splenic IFN-γ T-cell responses were similar for all vaccinated mice, with a trend towards higher responses in M1.TM-immunized mice on Day 7 that did not reach statistical significance (Figure S2E).

### Immunization with mRNA encoding M1.NP elicits superior T follicular helper (T_FH_) cell induction but lower total T-cell response

Following the observation that M1.TM may induce more IFN-γ^+^ T cells than M1.Mono and M1.NP (Figure S2E), we sought to further explore T-cell responses to each M1 design following a priming vaccine dose. We designed an experiment to simultaneously characterize T-cell responses in detail and confirm our previous observation that GC B-cell induction is enhanced for M1.NP using a parallel method, immunofluorescence microscopy (IF). BALB/c mice were immunized IM with 1 µg of M1.Mono, M1.TM or M1.NP mRNA or mock immunized with PBS in each leg (2 µg total) and euthanized at Day 7 or Day 10 after vaccine administration (Figure 5A). These timepoints were selected based on the GC induction pattern seen in the previous experiment.

**Figure 5:**
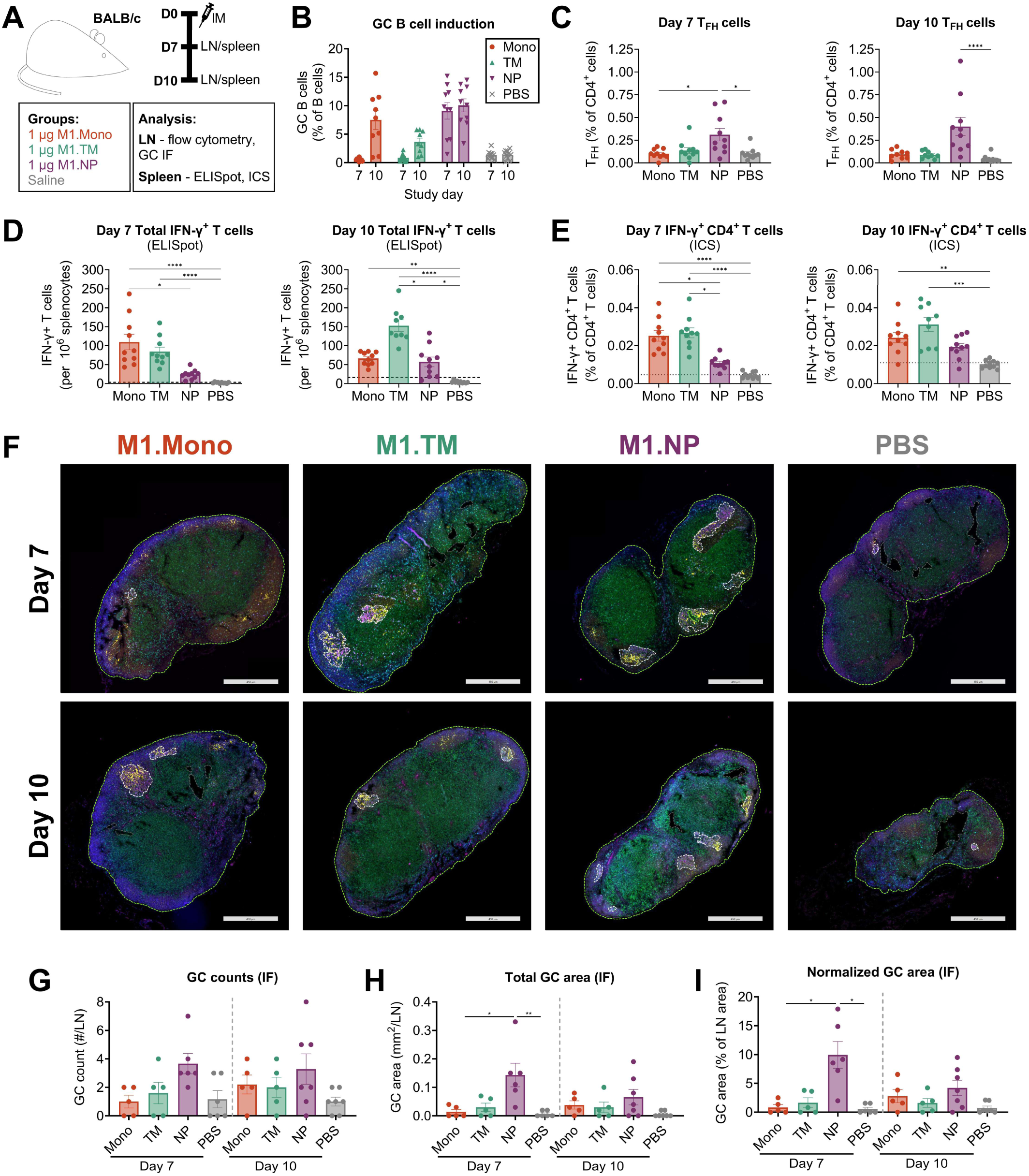
M1.NP immunization favors B cell responses while M1.TM enhances T cell responses. **(A)** Experiment schematic illustrating immunizations, tissue collections and associated analyses. **(B)** Total GC B cells as a percentage of total B cells on Days 7 and Day 10 following immunization. **(C)** T_FH_ cells (LiveDump^−^ CD4^+^PD1^+^CXCR5^+^) measured by flow cytometry on Days 7 and 10. **(D)** IFN-γ^+^ ELISpot counts from mouse splenocytes stimulated with M1 peptides on Day 7 or 10 following immunization. **(E)** Splenic IFN-γ^+^ CD4^+^ T cells measured by ICS following M1 stimulation on Days 7 and 10. **(F)** Representative IF images of draining LN sections at Days 7 and 10 post immunization. DAPI is shown in blue, CD3 in green, BCL-6 in magenta, CD19 in yellow, and Ki67 in cyan. Green dashed lines indicate LN margins and white dashed lines indicate GC margins. The scale bar is 450 µM. **(G-I)** Number of GCs observed per LN section (G), total GC area per section (H), and GC area normalized to total LN area (I) determined from IF at Days 7 and 10 with each point representing a LN from a single mouse. For all panels, data are mean ± SEM. For C, D, E, G, H and I statistical significance was assessed using a Kruskal-Wallis test with Dunn’s multiple comparisons test: ∗p < 0.05, ∗∗p < 0.01, ∗∗∗p < 0.001. Non-significant differences are not indicated. For ELISpot and ICS, horizontal dotted lines represent the average positivity of all mock peptide stimulation conditions.

T_FH_ induction and total, dark and light zone GC B cells were measured in one draining LN by flow cytometry.^34^ The pattern of total GC B-cell induction (Figure 5B) confirmed the previous findings (Figure 4B) with no differences in dark zone/light zone distribution observed between vaccination groups (Figure S3A and S3B). Consistent with this enhanced GC B-cell induction (Figure 5B), M1.NP vaccination uniquely induced strong T_FH_ responses (Figure 5C, Figure S3C). However, M1.Mono and M1.TM were associated with greater total splenic T-cell responses measured by IFN-γ ELISpot (Figure 5D). Notably, M1.TM elicited the greatest total IFN-γ^+^ T cells overall by Day 10 (Figure 5D). These trends were confirmed by intracellular cytokine staining (ICS) analysis, which showed enhanced IFN-γ^+^ CD4^+^ T-cell (Figure 5E) and TNF-α^+^ CD4^+^ T-cell (Figure S3D and S3E) induction following immunization with M1.Mono and M1.TM compared with M1.NP immunization (Figure 5E). Low CD8^+^ T-cell induction was observed across groups, with some signal for M1-specific CD8^+^ T cells induced by M1.TM immunization (Figure S3D and S3E). Together, these findings suggest a potential trade-off between humoral and cell-mediated immune responses for nanoparticle vaccine designs, whereas membrane display may be associated with more balanced antigen-specific B-cell and T-cell induction.

Assessment of the GCs by IF on Days 7 and 10 was conducted on a second LN. GCs were identified by staining for DAPI, Ki67, CD19, CD3 and BCL-6 (Figure 5F, Fig S3F-K) and GC size and number determined using an automated quantitation approach. IF corroborated the results obtained by flow cytometry, showing that M1.NP immunization induced a larger number of GCs (Figure 5G) and that these GCs occupy a larger area of the LN (Figure 5H and 5I).

## DISCUSSION

The mechanisms underlying enhanced B-cell activation, maturation, and antibody responses for antigens displayed on protein nanoparticles relative to smaller monomeric or oligomeric equivalents are understood in the context of recombinant protein vaccines.^12^ First, repetitive antigen arrays on protein nanoparticles efficiently crosslink BCRs on cognate B cells, providing initial activation signals.^9^ Second, larger particles are better retained and more stable in secondary lymphoid tissues following lymphatic transport of antigen from the injection site, versus smaller particles which are depleted more rapidly.^35^ These features can alter not only the number and nature of B cells responding to immunization but also the duration of response.^9,35^ Prima facie, mRNA-encoded equivalents of monomers, oligomers and protein nanoparticle antigens should share these features; however the *in situ* production of protein antigen from mRNA vaccines introduces additional complexities. mRNA vaccines transfect cells at the injection site (i.e., muscle following IM injection) producing protein antigen that is transported from the injection site via lymphatic flow, but they also transfect immune cells resident in, or trafficking to, the draining LN.^36,37^ This production pattern renders protein dynamics more difficult to compare across different antigen architectures for mRNA vaccines than for recombinant protein vaccines.

As an additional and important distinction, mRNA vaccines can encode a fourth antigen form: cell surface-displayed, plasma-membrane anchored antigen. Surface-displayed antigen should be capable of achieving multivalent BCR ligation potentially comparable to that induced by protein nanoparticles.^38^ However, B-cell internalization following BCR ligation could differ in efficiency and/or utilize distinct mechanisms compared to soluble antigens. Furthermore, how membrane-displayed antigen is retained in the LN to sustain GC responses remains poorly understood, in contrast to soluble antigens, whose extended retention on follicular dendritic cells as complement- or immunoglobulin-bound immune complexes is well established.^39^ Many efforts to address these questions have drawn on COVID-19 mRNA vaccines encoding the SARS-CoV-2 spike protein. However, spike is an atypical antigen: it is a large (>1200 amino acid) polypeptide that forms a homotrimer on the cell surface and may generate a secreted component via proteolytic cleavage.^40,41^ The universal applicability of lessons from studies of spike is uncertain. Thus, much remains unknown about the interplay between immune response and antigen architecture for mRNA vaccines.

Here, we demonstrate that mRNA-launched nanoparticles induce GC responses, and antibody production with enhanced protection from viral disease as predicted by recombinant protein precedents. Notably, the integral membrane design performed similarly to soluble monomer and trimer with respect to GC B-cell induction, suggesting the multivalent display of antigen on a nanoparticle is uniquely effective at B-cell activation compared with multivalent display on the cell surface. However, we also identify a potential trade-off with respect to T-cell induction for nanoparticle designs, especially when compared with surface-displayed antigen. The quantitative and qualitative differences observed following immunization with M1.NP and M1.TM illustrate how conscientious mRNA vaccine design can tailor immune responses to meet the specific demands for protection from a given pathogen. Targets where T cells are dispensable could most clearly benefit from protein nanoparticle-display. For instance, the RH5 protein of malaria is a target for blood stage infection, where pre-existing high-titer antibody responses are the key to protection.^42^ However, for indications where mechanisms of protection are uncertain, or where both antibody and cellular immunity are implicated, the more conservative approach of membrane display may be superior.

We identified increased magnitude of GC induction and greater BCR diversity as likely mechanisms driving enhanced humoral responses via nanoparticle-antigen display. This change in repertoire usage may be caused by more permissive BCR activation by nanoparticle display as higher valency antigens possess avidity, lowering the affinity barrier for BCR-antigen binding and enabling BCR clustering and more potent activation compared with a monovalent antigen.^43^ The enhancement in GC induction and diversity relative to secreted monomer and trimer were anticipated from protein subunit vaccine studies.^9,12,29^ However, the clear superiority of nanoparticle M1 compared with the membrane-bound form is striking as cell-surface display could facilitate similar multivalent antigen clustering.^44^ This potentially points to the importance of spatially organized or clustered multivalency for enhanced GC induction, which an anchored antigen may not reproducibly achieve due to diffusion and freedom within the membrane. Future investigation of the enhanced B-cell activation by nanoparticle display relative to cell-surface display is warranted, with features including biodistribution, BCR cross-linking, B-cell antigen internalization, antigen retention, antigen density and stability as important starting points. The mechanisms underlying the enhanced induction of T-cell responses by cell surface localization also require future investigation, with particular importance for cancer vaccines which have the primary goal of eliciting T-cell activation. While the overperformance of M1.TM relative to the soluble M1 forms might be expected based on retention in vaccine-transfected cells, the differences between M1.Mono and M1.NP T-cell induction may result from complex mechanisms beyond antigen localization. These findings link protein structure to immunological outcomes in the context of mRNA vaccines and have the potential to optimize future mRNA vaccine programs through conscientious antigen design.

A key limitation of this study is the focus on M1; it is possible that proteins with specific structural features achieve greater benefit through nanoparticle-display or plasma membrane anchoring relative to other design strategies. Future work exploring whether the design principles established here apply to targets with different structural features, e.g. greater size, native multimers, post-translational modifications, etc. will be important to further refine mRNA vaccine design principles. An additional limitation of the use of M1 and orthopoxviruses is the high level of conservation of M1 orthologs. Given our observation that nanoparticle display broadens the GC B-cell repertoire, a more variable target such as influenza hemagglutinin, SARS-CoV-2 spike or HIV envelope would allow exploration of differences in recognition breadth.^45,46^ In this regard, clinical trials of mRNA-launched nanoparticles against HIV have shown promise in eliciting broadly neutralizing antibody precursors in human clinical trials, consistent with our observations of higher diversity in the primary GC response.^47,48^

## ACKNOWLEDGEMENTS

This work was supported in part by funding from the Coalition for Epidemic Preparedness Innovations (CEPI). Negative-stain data were collected at the MEMS at Harvard Medical School. We are grateful for the support of many of our colleagues at BioNTech, including members of the BNT166 team, especially Dawn Myscofski and Frank Bahner, and the Publications team, especially Fiona Powell and Amanda Gallagher.

## AUTHOR CONTRIBUTIONS

**Conceptualization:** A.C.W., G.M.P., C.L.D., N.R.W., A.Z.

**Methodology:** A.C.W., M.M., P.T., J.D.M., H.D., Y.Q., A.R., G.M., A.Z.

**Investigation:** A.C.W., M.M., P.T., J.D.M., H.D., S.H., Y.Q., A.R., G.M., L.H.H., A.G., H.M., E.M., H.H.

**Writing – Original Draft:** A.C.W., A.Z.

**Writing – Review & Editing, Supervision:** A.C.W., L.R.L.D., R.B.G., A.P., A.Z.

## SUPPLEMENTAL INFORMATION

### METHODS

#### Measurement of *in vitro* expression of M1 antigens by flow cytometry

293T cells (AbCam) were seeded in Dulbecco’s Modified Eagle Medium (DMEM) supplemented with 10% fetal bovine serum (FBS) and 1% Pen/Strep in 24-well plates with a cell density of 4 × 10^5^ cells/well 6 hour (h) prior to transfection. LNP-formulated mRNA was diluted to 8 µg mRNA/mL in Opti-MEM and 50 µL/well of mRNA/LNP solution was added directly to cells. The plate was gently mixed and centrifuged at 500 × g for 5 min before incubating at 37°C and 5% CO_2_ for 18 h. Following incubation cells were prepared for flow cytometry. Culture media was removed and the cells were gently liberated from the plate surface by repetitive pipetting. Each sample was then split into two, with one half used for detection of total protein by fixing and permeabilizing and the other for cell-surface protein.

For total protein detection, cells were transferred to a 96-well plate and stained with 50 μL LIVE/DEAD Fixable Near-IR Dead Cell Stain (ThermoFisher L10119) diluted 1:1000 in Dulbecco’s Phosphate-Buffered Saline (DPBS) for 15 min at room temperature. Cells were then washed with DPBS + 1% FBS (FACS buffer), centrifuged at 500 × g for 5 min at 4°C and fixed with 100 μL BD fixation buffer (BD Biosciences 554655) for 20 min at 4°C. Following fixation, cells were washed with BD permeabilization buffer (BD Biosciences 554723), centrifuged at 500 × g for 5 min at 4°C and stained with 2 µg/ml anti-L1 antibody (Abeomics 12-8115) diluted in permeabilization buffer. Afterwards, cells were washed twice with permeabilization buffer and incubated with a secondary anti-human antibody labelled with PE (BioLegend 410707) in BD permeabilization buffer for 30 min at 4°C. Finally, cells were washed twice with FACS buffer and resuspended in FACS buffer before acquisition on a BD FACSymphony A5 SE. For surface protein detection, the remaining cells for each sample were transferred to a separate 96-well plate. Cells were stained with FACS buffer containing 1:1000 diluted LIVE/DEAD Fixable Near-IR Dead Cell Stain and 2 µg/ml anti-L1 antibody for 30 minutes at 4°C. Cells were then washed with FACS buffer and incubated with anti-human IgG-PE (Biolegend) diluted 1:200 in FACS buffer for 30 min on ice. Following the secondary staining, cells were again washed twice with FACS buffer and resuspended in FACS buffer before acquisition on a BD FACSymphony A5 SE.

#### M1 secretion quantification by Western blot

DNA plasmids containing M1.Mono, M1.Tri, and M1.NP sequences were synthesized by Genscript USA using the pcDNA3.4 vector. M1 sequences included an exogenous HSV-gD N-terminal signal peptide and 6X His (GSHHHHHHGGS) or FLAG (GSDYKDDDDKGGS) tag for purification or quantification. 50 mL of Expi293F cells (ThermoFisher) were transfected according to the manufacturer’s instructions and grown in suspension at 37°C, 8% CO_2,_ 80% humidity rotating at 150 rpm. After four days, cell suspensions were clarified twice by centrifugation at 500 x g for 5 minutes then 3000 x g for 5 minutes. Clarified samples containing FLAG-tagged M1 variants were diluted into 4x sodium dodecyl sulfate-polyacrylamide gel electrophoresis (SDS-PAGE) reducing buffer (Bio-Rad) and boiled at 95°C for 10 minutes prior to loading onto a 4 - 15% Bis-Tris gradient gel (Invitrogen). Dilutions of purified FLAG-tagged M1 protein were loaded onto the same gel to serve as a standard curve for the experimental sample. Following SDS-PAGE, the gel was transferred to a polyvinylidene fluoride (PVDF) membrane. Total protein stain (ThermoFisher) was added for 20 minutes at room temperature prior to antibody staining as a loading control. The membrane was first stained with mouse anti-FLAG tag (Genscript, USA) diluted 1:5000 in casein blocking buffer overnight at 4°C to determine the total amount of FLAG-tagged protein in each sample. The next day the membrane was washed thrice with phosphate buffered saline with Tween-20 (PBST, ThermoFisher) and stained with goat anti-mouse-AF680 (Jackson laboratory) diluted 1:50,000 in casein blocking buffer for 60 minutes at room temperature. The membrane was washed thrice in PBST prior to imaging. Imaging and image processing was done on an iBright system and analysis software (ThermoFisher).

#### Size Exclusion Chromatography and Dynamic Light Scattering

Clarified supernatant containing His-tagged M1 protein was rotated at 4 °C with buffer exchanged Ni^2+^-excel resin (Cytiva) overnight. Incubated beads were washed thrice with 50 mM Tris, 300mM NaCl, 30 mM imidazole buffer solution (pH 8.0) and eluted with 50 mM Tris, 300 mM NaCl, 300 mM imidazole buffer solution (pH 8.0). Elutions were combined, concentrated and buffer exchanged into 50 mM Tris, 300 mM NaCl (pH 8.0) using 10kDa or 100kDa molecular weight cut off centrifugal filters (Amicon). Purified protein was filtered prior to loading onto an s2000 column (Phenomenex) for analytical size exclusion (Agilent) or loading 80 µL into a cuvette prior to running on a DynaPro (Wyatt) and analyzed using Dynamics (Wyatt).

#### Negative stain electron microscopy

Purified M1.NP protein was adsorbed to glow-discharged carbon coated copper grids (Ted Pella) for 30 seconds prior to washing with buffer and staining with freshly prepared ∼2% uranyl formate stain. Micrographs were recorded using Gatan Digital Micrograph on a 120kV ThermoFisher Tecnai T12 with Gatan Ultrascan 895 4K x 4K CCD camera at 52,000 nominal magnification. The defocus was between 1.0 - 2.0 µm under focus.

#### Preparation of mRNA-Loaded Lipid Nanoparticles (LNPs)

mRNA-loaded lipid nanoparticles (LNPs) were formulated by combining an aqueous phase containing mRNA (0.2 mg/mL) diluted in 0.05 M citrate buffer (pH 4.0) with an organic phase composed of a lipid mixture dissolved in ethanol. The lipid mixture consisted of BHD-C2C2-PipZ, DSPC, cholesterol, and DMG-PEG2000 at molar fractions of 47.5:40.5:10:2, respectively, with an N/P ratio of 6 and a total lipid concentration of 22.73 mM. The two phases were mixed at a 3:1 volume ratio using a T-mixing junction (0.5 mm ID PEEK) at a total flow rate of 40 mL/min. Syringe pumps (Harvard apparatus, MA, USA) were used to control the flow rate of the solutions. To neutralize and reconstruct the LNP structure, the resulting mixture was dialyzed overnight against 10 mM Tris buffer (pH 7.4) using a Slide-A-Lyser dialysis cassette with a 10kDa MWCO (Thermo Fisher Scientific, Waltham, MA, USA). The LNPs were then concentrated via ultrafiltration using an Amicon Ultra-15 unit (MWCO 100 kDa) (Merck Millipore Ltd., Carrigtwohill, Co. Cork, Ireland, UFC910096) and subsequently diluted with a sucrose solution prepared in 10 mM Tris buffer and stored at −70±10°C. Sucrose was incorporated as both an isotonic agent and cryoprotectant. The final formulation contained mRNA at a concentration of 0.5 mg/mL, with the buffer composition adjusted to 10 mM Tris and 300 mM sucrose at pH 7.4.

#### Mouse studies

Three mouse studies were conducted at two test facilities, Bioqual Inc and Biomodels LLC. For all studies, housing and care of mice conformed to the standards of the Association for Assessment and Accreditation of Laboratory Animal Care (AAALAC). The Institutional Animal Care and Use Committee (IACUC) of Bioqual reviewed and approved the VACV-WR challenge protocol (protocol number 23-054P). The IACUC of Biomodels reviewed and approved the lymphocyte analysis studies protocols (approval number 25-0606-5).

<u>i) Immunogenicity and VACV protection (conducted at Bioqual, Inc, Rockville, MD)</u> –Groups of 10 six- to eight-week old male and female BALB/cAnNHsd mice (Inotiv) were administered an IM injection of either 1 µg or 100 ng mRNA on Study Days 0 and 21. A group of 10 mice was also administered saline (0.9% NaCl) as a vehicle control on the same days. Serum was obtained from peripheral blood collections on Days −1, 7, 20, 28 and 42. Following the final blood collection on Day 42, all animals were challenged intranasally (IN) with 5 × 10^4^ PFU VACV-Western Reserve in a total volume of 50 μL per animal. Animals were monitored daily for weight loss and survival for 14 days following challenge.
<u>ii) MPXV clade IIb protection (conducted at Bioqual, Inc, Rockville, MD) - Groups of 10 six-to eight-week old male CAST/EiJ (Jackson Labs) mice were</u> administered an IM injection of 1 µg mRNA on Study Days 0 and 21. A group of 10 mice was also administered saline (0.9% NaCl) as a vehicle control on the same days. On Day 56 all animals were challenged IN with 5 × 10^4^ PFU clade IIb MPXV (USA/MA001/2022) in a total volume of 50 μL per animal (25 µL per nare). Animals were sacrificed three days post infection and lungs collected for viral load measures.
<u>iii) GC B cell and T cell analysis (conducted at Biomodels, Waltham, MA)</u> – Groups of 40 10 – 12-week-old male BALB/cAnNTac mice (Taconic) were administered an IM injection of 1 µg mRNA or a mock treatment with saline on Day 0. Eight animals from each group were euthanized by CO_2_ asphyxiation on Days 4, 7, 10, 14 and 21 and inguinal LNs collected and used to prepare single cell suspensions for flow cytometry and sorting. On Days 7 and 21, spleens were collected and used to prepare single cell suspensions for ELISpot analysis of M1-specific T cells.
<u>iv) T cell analysis and LN immunofluorescence (conducted at Biomodels, Waltham, MA)</u> – Groups of 20 8 – 10-week-old male BALB/cAnNTac mice (Taconic) were administered two IM injections of 1 µg mRNA each in both legs or mock treated with saline on Day 0. Ten animals from each group were euthanized by CO_2_ asphyxiation on Days 7 and 10. Inguinal LNs collected and used to prepare single cell suspensions for flow cytometry or for immunofluorescence microscopy. Spleens were collected for ELISpot and ICS analyses of M1-specific T cells.

### ELISA

ELISA plate wells were coated with 100 ng recombinant M1 protein in 100 µL DPBS. The plates were covered and incubated at 4°C overnight. The following morning the plates were washed three times with 300 µL/well PBST using a plate washer. The wells were then blocked with 250 µL of a blocking buffer containing casein (Sigma) for 1 hour at 37°C. Block solution was removed, and the plates were washed three times with 300 µL/well PBS-T. A 3× dilution series of each serum sample beginning at a 100× dilution was generated using blocking buffer as diluent. 100 µL of each dilution for each sample was applied to two wells coated with the target antigen. The plates were then incubated at 37°C for 1 hour and washed three times with 300 µL/well PBS-T. Anti-mouse IgG-HRP (Jackson laboratories) was diluted 1:5000 in blocking buffer and 100 µL applied to each well. Plates were incubated with secondary antibody for 45 min at 37°C, then they were washed three times with 300 µL/well PBS-T. Plates were developed by adding 100 µL/well TMB substrate and incubating for 8 min at RT. Development was stopped by adding 100 µL 0.16 M sulfuric acid to each well. Absorbance was read at 450 nm using a plate reader (Envision). Half maximal binding titers were determined using non-linear regression in GraphPad Prism.

#### VACV-RFP neutralization

Vero cells (ATCC) were added to 96-well plates at a density of 10^4^ cells per well in DMEM supplemented with 10% FBS and incubated overnight at 37°C and 5% CO_2_. The day following cell plating, VACV-RFP (Imanis OV4007) and serum dilutions were prepared using DMEM supplemented with 10% FBS as diluent, combined, and incubated for 1 hour at 37°C. Following this incubation, media was removed from Vero cells and the serum and virus mixtures added to the wells. Plates were incubated overnight at 37°C and 5% CO_2_ and infected cells were visualized via RFP detection and counted using a Sartorius Incucyte. Half maximal neutralization titers were determined by non-linear regression in GraphPad Prism.

#### ELISpot

ELISpot assays were performed using a commercial mouse IFN-γ ELISpot kit (R&D systems) according to the manufacturer’s protocol with minor modifications. Briefly, 96-well ELISpot plates were blocked with serum-free assay media (X-VIVO + 1% Pen-Strep + 1% Glutamax) for at least 1 h at 37°C. Following blocking, 3 × 10^5^ cells suspended in 100 μL were added to respective wells. 100 μL of M1 peptide pool solution were then combined with the cell solutions to a final concentration of 0.3 µM for each individual peptide. The peptide pool contained overlapping 15mer peptides spanning the MPXV M1 sequence and the stock was prepared in DMSO prior to dilution in media. In select wells, 0.3 µM concanavalin A (ConA) or dimethyl sulfoxide (DMSO) solutions were also used in lieu of peptide to serve as positive and negative controls, respectively. Plates were incubated overnight in a 37°C humidified incubator with 5% CO_2_. After approximately 20 h, cells were removed from the plates and plates were incubated in detection antibody solution overnight at 4°C. The next day, streptavidin-alkaline phosphatase and ready-to-use substrate were added to the wells. Following development, the plates were air-dried and analyzed using an ELISpot plate reader (ImmunoSpot® S6 Core Analyzer, CTL). CD8^+^ T cell-specific ELISpot assays were conducted as above using CD4^+^ T cell-depleted splenocytes. CD4^+^ cells were depleted using the EasySep™ Mouse CD4 Positive Selection Kit II (STEMCELL Technologies) per the manufacturer’s protocol.

#### Analysis of lymphocyte populations by flow cytometry

Single cell suspensions of ipsilateral inguinal LNs were washed in FACS buffer and collected by centrifugation at 500 x g. For quantification and sorting of GC B cells, cell pellets were resuspended in FACS buffer containing 1 µg/mL of recombinant M1 bearing a FLAG tag and incubated on ice for 30 minutes. Following the antigen stain, the cells were washed thrice with FACS buffer and finally resuspended in FACS buffer containing detection reagents: LIVE/DEAD Fixable Near-IR Dead Cell Stain (ThermoFisher L10119), anti-mouse CD19-BV605 (Biolegend 115539), anti-mouse B220-BV711 (Biolegend 103255), anti-mouse CD95-PE/Cy7 (Biolegend 152617), anti-mouse Gl7-AF488 (Biolegend 144612), Anti FLAG-APC (Biolegend 142505), anti-mouse CD138-PE (Biolegend 142505), anti-mouse CD11c-BV421 (Biolegend 117329), anti-mouse CD4-BV421 (Biolegend 100437), anti-mouse CD8-BV421 (Biolegend 100737), and anti-mouse GR-1-BV421 (Biolegend 108433). Cells were incubated with FACS stain for 30 minutes in the dark at 4°C then washed twice. Cells were finally resuspended in 200 µL FACS buffer and analyzed on a Sony MA900. Total GC B cells (DUMP^−^CD19^+^ B220^+^ GL7^+^ CD95^+^) for vaccinated groups or bulk B cells (DUMP^−^CD19^+^ B220^+^) for mock immunized controls were sorted into RLT (Qiagen) buffer, pelleted, frozen and submitted for repertoire analysis to iRepertoire (Huntsville, AL, USA).

T_FH_ and light and dark zone GC B-cell analysis was conducted as for GC B cell sorting without M1 stain and with the following FACS stain composition: LIVE/DEAD Fixable Near-IR Dead Cell Stain (ThermoFisher L10119), anti-mouse GL-7-AF488 (Biolegend 144611), anti-mouse CXCR4-APC (BD 558644), anti-mouse CD95-PE/Cy7(Biolegend 152617), anti-mouse CD19-BUV-395 (BD 565965), anti-mouse B220-BUV496 (BD 612950), anti-mouse CD138-BV421 (BD 562610), anti-mouse CD86-RB705 (BD 570601), anti-mouse CD4 AF700 (Biolegend 100536), anti-mouse CD3e-BUV805 (BD 569192), anti-mouse PD-1 BV650 (Biolegend 135243), anti-mouse CXCR5-PE (BD 551959). The stained and washed cells were resuspended in 200 µL FACS buffer and analyzed on a Sony ID7000.

#### GC B cell BCR sequencing

Cellular RNA was extracted from sorted LN GC B cells using the SPRIselect Bead Extraction Procedure (Beckman Coulter) and then split for use as template in reverse transcription, generating two technical replicates (libraries) per sample and resulting in a total of 40 libraries. Samples were amplified using iR-Rep-Seq+ Mouse BCR Heavy, Kappa, and Lambda (HKL) primers, enabling coverage and isotype distinction of IgM, IgD, IgE, IgA, and IgG. Next-generation sequencing libraries were generated for all 20 samples. RepSeq+ technology (iRepertoire) was used to amplify B cell receptor heavy and light (BCR HKL) chain sequences while minimizing common sources of error associated with AIRR-seq analyses. [1]. This approach employs multiplexed primer pairs targeting individual V–D–J gene combinations to enable tag extension followed by global amplification of BCR HKL sequences. Unique molecular identifiers (UMIs) were incorporated during the reverse transcription step to label individual RNA molecules, thereby reducing PCR amplification bias and mitigating sequencing errors. Reverse transcription was performed using Qiagen OneStep RT-PCR mix with a proprietary constant-region (C-gene) primer mix developed by iRepertoire. First-strand cDNA was purified, and residual primers were removed using SPRIselect bead purification (Beckman Coulter). A second round of amplification was conducted using a V-gene primer mix, followed by SPRIselect bead purification. Final library amplification was performed with primers targeting communal sites engineered onto the 5′ ends of the C- and V-primers. The resulting libraries contained Illumina dual-index sequencing adapters, a 10-nucleotide random region, and an 8-nucleotide internal barcode associated with the C-gene primer. Sequencing coverage spanned from within the framework 2 region to the C-region, inclusive of CDR2, and CDR3. Amplified libraries were multiplexed, pooled equimolar, and sequenced by iRepertoire, Inc. on 100% of a NextSeq 1000 P1 600 cycle, generating a total of 85 million reads, averaging 2M reads per library. RepSeq+ sequencing raw data were analyzed by iRepertoire, Inc. using the iRmap program [2,3]. Briefly, sequence reads were de-multiplexed according to Illumina dual indices and barcode sequences. Merged reads were mapped to germline V, D, J, and C reference sequences using an IMGT reference library. CDR3 regions were identified, extracted, and translated into amino acids. The dataset was condensed by collapsing UMIs and CDR3 sequences to correct for sequencing and amplification errors. Reads sharing identical CDR3 and UMI combinations were condensed into a single UMI count. The resulting immune receptor sequence data span from the second framework region to the beginning of the constant region, including the CDR3 hypervariable region. All immune repertoire library preparation, sequencing, and primary data processing were performed by iRepertoire, Inc. (Huntsville, AL, USA).

#### Computational analysis of BCR repertoires

BCR repertoire data generated using the iRepertoire RepSeq+ pipeline were analyzed using custom Python scripts. Assembled sequence tables were pooled across technical replicates by time point, treatment group, and immunoglobulin chain (IGH, IGK, IGL), with metadata extracted from standardized file names. SHM was quantified using V-region mismatch counts and mutation frequencies for individual sequences. Group- and time point–specific summary statistics were computed using clone abundance–weighted approaches, including mean, median, and distributional quantiles. Distributions of SHM metrics were visualized using violin plots stratified by immunoglobulin chain, time point, and treatment group, with overlay of central tendency and dispersion measures. Immunoglobulin heavy chain isotype usage was assessed by calculating the relative frequencies of constant region annotations across groups and time points. All analyses were performed in Python using pandas and NumPy for data processing and seaborn/matplotlib for visualization.

#### ICS Assay

Fresh splenocytes were counted and plated at 2 × 10^6^ cells/well in 96-well U-shaped plates before re-stimulating with M1-specific overlapping peptide pools (1 μg/mL of each peptide) and control (DMSO 0.7%) in RPMI1640+GlutaMax+HEPES with 10% FBS and 1% PennStrep for incubation at 37 °C in the presence of brefeldin-A (10 μg/mL) for 5 hours. After 5 hours, cells were washed and stained with Zombie Yellow Fixable Viability dye (Biolegend) for 10 min on ice in 1x PBS. Cells were washed with buffer (1X PBS + 5% BSA) before surface staining with antibodies targeting CD3 (clone 145-2C11, BUV563; Thermo), CD4 (clone GK1.5, BUV395; BD), CD8 (clone 53-6.7, BUV805; BD) and CD45 (clone 30-F11, SparkPLUS Violet 475; BioLegend). Following surface staining, cells were fixed and permeabilized using BD Cytofix/Cytoperm™ Fixation/Permeabilization Kit prior to intracellular staining with antibodies against IFN-γ (clone XMG1.2, AF488; BioLegend), TNF-α (clone MP6-XT22, RB705; BD), IL-2 (clone JES6-5H4, R718; BD), IL-4 (clone 11B11, BV605; BioLegend) CD69 (clone H1.2F3, APC; BioLegend), and CD154 (clone MR1, PE-Cy7; BioLegend). After staining, cells were washed using Perm Buffer and resuspended in FACS buffer. Single color spectral references were generated for each fluorophore using UltraComp beads (eBiosciences) and splenocytes were used to generate an autofluorescence reference. Spectral unmixing was performed and samples were analyzed using a SONY-ID7000 and data were analyzed using FlowJo v10 (BD Biosciences).

#### Immunofluorescence Staining

Formalin-fixed left inguinal lymph nodes were embedded whole in a single block for each animal and sectioned at approximately 4 µm. Slides were immunolabeled using Cell Signaling Technology (CST) SignalStar™ oligo-conjugated antibodies using the preloaded Bond SignalStar protocol: CD3 (CST #92858S), Ki-67 (CST #42999S), and CD19 (CST #96289S), each at 1:50 dilution, using the SignalStar Miniplex IHC Buffer Kit (CST #63043S) and following CST’s recommended protocol. Antigen retrieval was performed with Leica Bond ER2 for 40 minutes per CST’s protocol. After the SignalStar run was complete, a probe clean was performed according to CST’s protocol. Sections were then stained for BCL6 (Abcam #ab243150; 1:50, 60 min) with no additional antigen retrieval; antibody was detected with anti-rat Alexa Fluor 594 (Abcam #ab150160; 1:100, 60 min). Nuclei were counterstained with DAPI (4′,6-diamidino-2-phenylindole; CST #4083S; 1:20000, 5 min). All IF slides were digitized using an Olympus VS200 slide scanner with a maximum 40X objective and images were imported into Visiopharm for image analysis. A deep learning algorithm trained for tissue detection was applied to each slide to generate lymph node regions of interest (ROIs). Histologic artifacts and areas of tissue separation were manually excluded from these ROIs. Within the lymph node region, an ACVP board-certified veterinary pathologist manually annotated all germinal centers within each lymph node based on high density regions of BCL6 nuclear positivity within follicles; additional context for germinal center margins was provided using DAPI, CD19, CD3, and Ki67 labels to corroborate general lymph node architecture.

## SUPPLEMENTAL FIGURES

**Figure S1:**
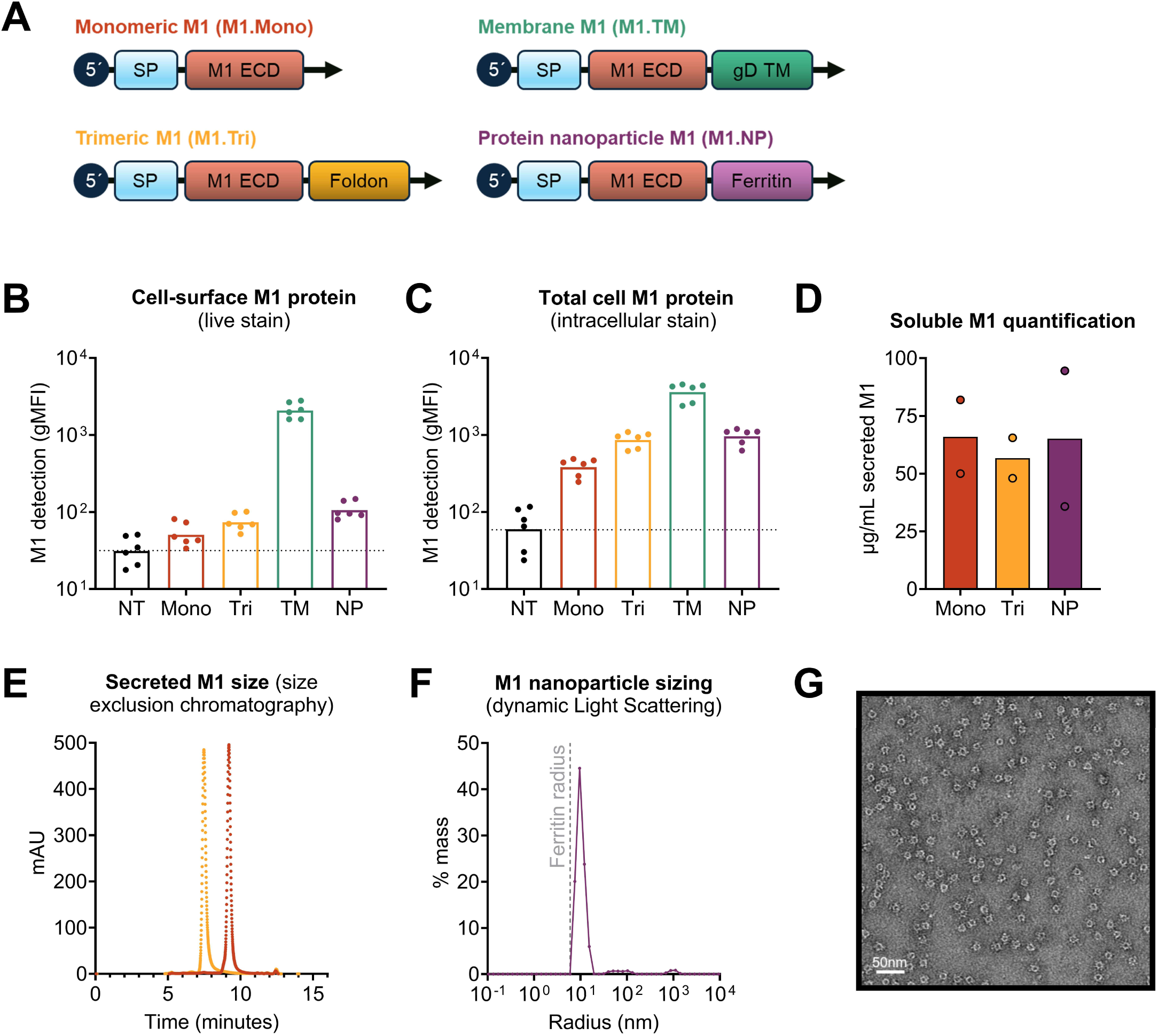
*In vitro* characterization of the M1 antigens: **(A)** Schematics representing M1 antigen design. **(B & C)** Flow cytometry (B) surface and (C) total staining comparing M1 expression from mRNA transfection in 293T cells. **(D)** Western blot quantification of secreted M1 protein in culture supernatant following transfection of 293T cells. **(E)** Size exclusion chromatography of M1.Mono and M1.Tri following IMAC purification to identify their relative sizes. **(F)** Dynamic light scattering of M1.NP to identify the hydrodynamic radius. **(G)** Representative negative stained electron micrograph of M1.NP. Bars represent mean or geometric mean.

**Figure S2:**
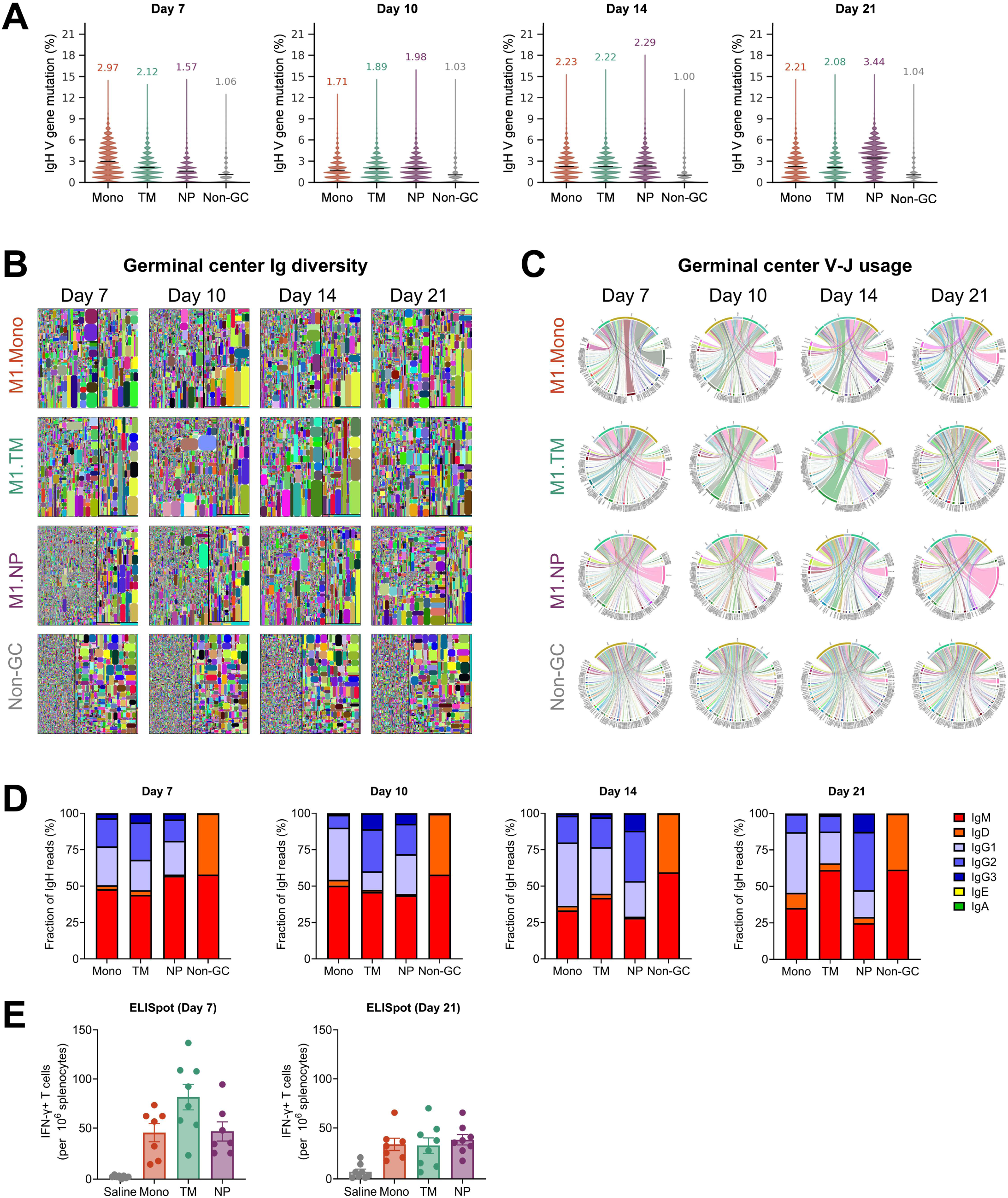
Full time course for GC BCR repertoire analysis. **(A)** IgH V_H_ mutation count as a percentage on Days 7, 10, 14 and 21. **(B)** Clonal diversity representation of GC Ig repertoires for M1 mRNA vaccine groups or from non-GC total B cells from mock vaccinated animals on Days 7, 10, 14 and 21. Each colored block represents a distinct clone and the size of the block is proportional to the number of B cells assigned to that clonal family. The data are arranged in sections with IgH, Igλ and Igκ clockwise from left. **(C)** Chord diagram displaying V-J usage for IgH on Days 7, 10, 14, and 21. **(D)** Bar plot showing each IgH isotype as a fraction of total reads on Days 7, 10, 14 and 21. For panels A – D, Day 7 and 10 for all plots are also shown in Figure 2 as described in the text. **(E)** IFN-γ ELISpot counts from mouse splenocytes stimulated with M1 peptides on Days 7 and 21 after immunization. Bars represent mean values, error bars are SEM.

**Figure S3:**
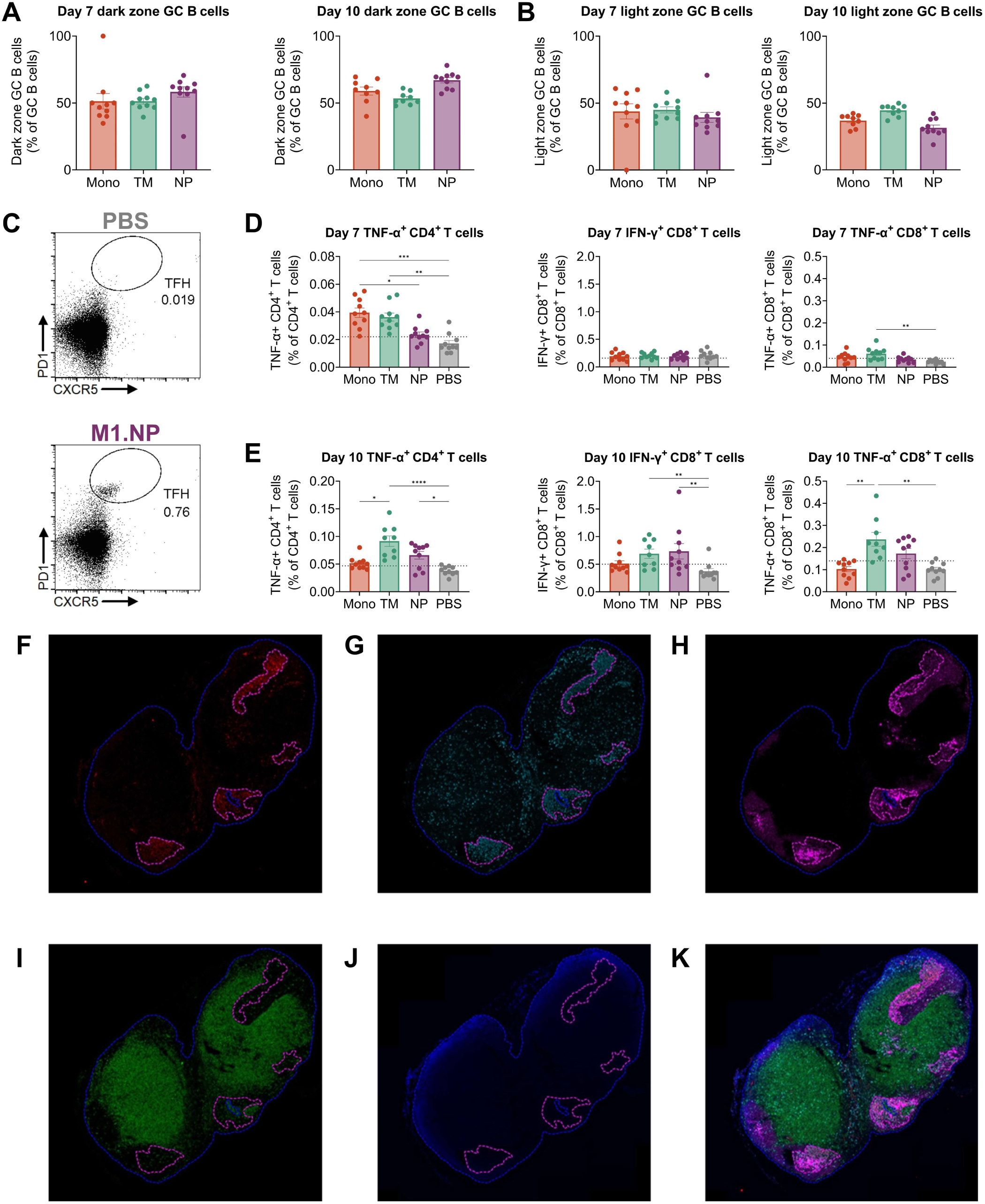
Representative GC B cell subset, T_FH_ gating and single channel IF analyses. **(A)** Dark zone (LiveDump^−^CD19^+^B220^+^GL7^+^CD95^+^CXCR4^+^) **(B)** and light zone (LiveDump^−^CD19^+^B220^+^GL7^+^CD95^+^CD86^+^) GC B cells evaluated by flow cytometry on Days 7 and 10. **(C)** Representative gating strategy for lymph node T_FH_ cells (LiveCD4^+^PD1^+^CXCR5^+^). **(D & E)** Splenic TNFα^+^ CD4+ T cell and splenic IFN-γ^+^ and TNFα CD8^+^ T cells measured by ICS following M1 stimulation on Days 7 (D) and 10 (E). **(F – K)** Single channel IF images of draining LNs with (F) BCL6, (G) Ki67, (H) CD19, (I) CD3, (J) DAPI, and (K) merged. LN margin (dashed blue line), GC margin (dashed magenta line), excluded region or artifact (dashed gray line) are shown. For panels A, B, D and E bars represent mean values, error bars are SEM. Statistical significance was assessed using a Kruskal-Wallis test with Dunn’s multiple comparisons test: ∗p < 0.05, ∗∗p < 0.01, ∗∗∗p < 0.001. Non-significant differences are not indicated. Dotted lines represent the average positivity of all mock peptide stimulation conditions.

